# From Automated Modeling of a Regulatory T-Cell Population to Generative Reconstruction of its Tissue Adaptation

**DOI:** 10.64898/2026.12.10.773078

**Authors:** Sumanta Ray, Jinran Wu, Geoffrey McLachlan, Saumyadipta Pyne

## Abstract

Our past studies have produced some of the early computational methods for automated identification of key cell populations based on high-dimensional measurements made at single cell level. Here we consider the problem of reconstructing the unobserved cellular dynamics in the form of plausible intermediate states between the observed initial and the final transcriptomes. The Generative Reconstruction of Artificial Intermediate Lineages (Grail) framework addresses it using diversity-preserving anchors, latent representation learning, interpolation, and adversarial decoding. Thus, we produced a compact and reproducible Grail-based reconstruction of regulatory T-cell (Treg) tissue adaptation from mesenteric lymph node to colon using a single-cell RNAseq dataset. Among the 8124 Tregs, 2437 early- or late-like cells defined the endpoints while 5687 cells were held out for post hoc assessment. The generated transcriptomic profiles exhibited monotone endpoint progression and the expected direction of change for 18 of the 19 marker programs. However, direct expression-space interpolation was closer to classifier-matched held-out cells by a PCA-space Wasserstein criterion. This use case demonstrates the role of Grail as an insightful hypothesis generator for unobserved Treg states, while emphasizing that such synthetic continuity is not equivalent to recovery of a true biological history.

## 1. Introduction

The 2025 Nobel Prize in Physiology or Medicine was awarded to Mary Brunkow, Fred Ramsdell, and Shimon Sakaguchi “for their discoveries concerning peripheral immune tolerance”; indeed, for their groundbreaking work on regulatory T cells.(Benoist *et al*., 2025) Commonly known as Tregs, these form a subpopulation of T cells described by the Nobel Committee as the immune system’s “security guards” that prevent other immune cells from attacking the body’s own tissues and maintain peripheral immune tolerance.(Bluestone *et al*., 2026) Thus, Tregs contribute to immune homeostasis with the critical unresponsiveness to self-antigens and suppressing exaggerated immune responses.(Rocamora-Reverte *et al*., 2021) In the 1970s, Gershon and colleagues first discovered T cells that suppress the immune response of antigen-specific T cells.(Green *et al*., 1983) Sakaguchi et al. found in 1995 that CD4+ T cells overexpressing CD25 surface molecules had immunosuppressive functions in mice and named these as CD4+CD25+ regulatory T cells or Tregs.(Sakaguchi *et al*., 1995) In the early 2000s, after Brunkow and Ramsdell as well as Rudesnsky and Sakaguchi groups established the transcription factor Forkhead box P3 (Foxp3) as a Treg-specific marker, there followed a number of studies to characterize the population and gain a deeper understanding of Treg biology.(Benoist *et al*., 2025)

The identification of key cellular populations such as Tregs motivated advances in statistical methodology for high-dimensional single-cell data analysis. In particular, Pyne *et al*. (2009) developed FLAME, a computational platform for automated flow cytometric data analysis that extended the scope of model-based clustering in immunology. FLAME employed finite mixtures of multivariate skew-normal and skew-*t* distributions, with the normal and *t* distributions as symmetric special cases, and used an expectation–maximization (EM) algorithm for parameter estimation. This formulation allowed the multivariate measurements of individual cells to be modeled by mixture components that accommodate asymmetric population distributions. Using high-dimensional cytometric measurements, FLAME identified, in an unsupervised manner, a rare CD4+CD25+Foxp3+HLA-DR+ Treg subpopulation that accounted for less than 1% of the sample, without relying on training labels or manual gating. The estimated component parameters provided a systematic basis for characterizing individual cell populations within a sample. In the following years, the field of computational cytometric analysis witnessed rapid growth with FLAME counted among its most successful automated platforms.(Aghaeepour *et al*., 2013)

Since the nineteenth-century studies of biological phenotypes by Pearson (1894), symmetric distributions, particularly the univariate Gaussian, have been widely used to model phenotypic variation. However, heterogeneous cellular populations may contain subpopulations with asymmetric variation across different dimensions. The multivariate skew-mixture formulation by FLAME for such complex immunophenotypes introduced the first models to identify distinct non-Gaussian subpopulations from an intermixed population, which paved the way for many interesting results.(Lee *et al*., 2016a, 2017, 2021b) While the skew distributions allowed FLAME to capture dynamically emerging patterns within a cell subpopulation – often occurring as outliers in heavy tails – the next statistical task was to establish the correspondence among populations across time points, stimulation and other experimental conditions, and controls. FLAME introduced automated registration, which was subsequently extended through joint clustering and matching (JCM).(Pyne *et al*., 2014) By incorporating random effects into skew-mixture models, JCM accounted for inter-sample variation and enabled simultaneous cell-population alignment and supervised classification.(Lee *et al*., 2016b) Its utility was illustrated using leukemia, lymphoma, West Nile virus, and B-cell receptor datasets. Related methods have also been applied to public health (Pyne *et al*., 2015), disease surveillance (Ray and Pyne, 2012), the monitoring of cell-state transitions (Ho *et al*., 2012a), and the characterization of immune responses to monoclonal antibodies.(Rossin *et al*., 2011)

The introduction of FLAME (Pyne *et al*., 2009, 2010) was followed by a series of advances in skew-mixture models and related computational methodology. Frühwirth-Schnatter and Pyne (2010) presented a Bayesian formulation of multivariate skew-mixture models, while Lee and McLachlan (2014) investigated formulations of multivariate skew-*t* mixtures. The restricted and unrestricted skew-*t* models were subsequently unified within the canonical fundamental skew-*t* (CFUST) framework, with parameter estimation based on the EM algorithm (Lee and McLachlan, 2016). Computational developments included the EMMIXcskew R package (Lee and McLachlan, 2018), a parallel block EM algorithm (Lee *et al*., 2018), a greedy EM algorithm for estimating skew mixtures (Ho *et al*., 2012b), and a parallel variational Bayes mixture model for the rapid detection of rare cellular events (Qi *et al*., 2020). The scope of skew-mixture modeling was also extended to data fusion and statistical matching in the presence of incompletely observed variables (Ahfock *et al*., 2016, 2021, 2022). For high-dimensional clustering, skew factor models were developed to accommodate skewness in the latent factors, the errors, or both (Lee and McLachlan, 2021). Mixtures of factor analyzers based on scale mixtures of canonical fundamental skew-normal distributions further combined parsimonious covariance structures with the flexibility to model asymmetry and heavy tails (Lee *et al*., 2021a). For a review of skew distributions and their role in model-based clustering, see Lee and McLachlan (2022).

Population identification and cross-sample registration established a basis for studying changes in cellular phenotypes. A further statistical task is to construct candidate cellular states that may appear between the populations that are observed as “endpoints”, thus generating a stochastic description of a dynamic biological phenomenon. For instance, thymus-derived Foxp3+CD4+ Tregs enter the bloodstream and migrate through secondary lymphoid organs before homing to non-lymphoid tissues, e.g., skin, muscle, adipose tissue, lung, colon (Feuerer *et al*., 2009; Ali *et al*., 2017; Burzyn *et al*., 2013; Arpaia *et al*., 2015; Atarashi *et al*., 2011). Within these tissues, precursor Tregs undergo context-dependent specialization, adapting their transcriptomes to support tissue repair, metabolism, and immune homeostasis. The aim of this study is to produce a computational reconstruction of the intermediate states of adaptation of a given population of tissue Tregs (Figure 1).

**Figure 1:**
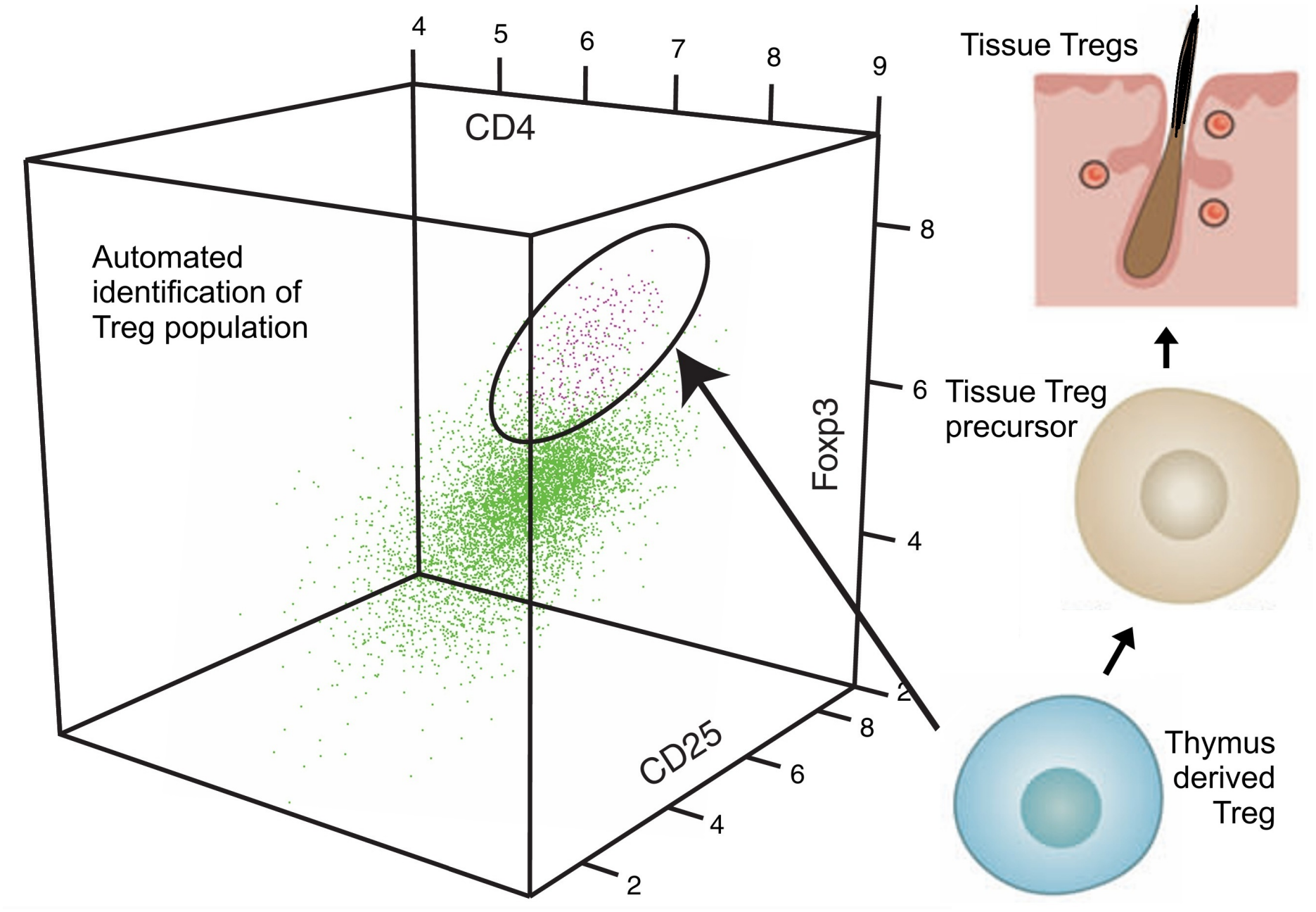
Treg characterization and cellular dynamics. High-dimensional flow cytometric data were modeled using FLAME to identify a rare Treg subpopulation automatically. Tregs migrate to non-lymphoid tissues, such as the skin, where they adapt to perform regulatory, regenerative, and other tissue-specific functions.

Single-cell RNA sequencing (scRNA-seq) extends flow cytometric analysis to transcriptome-wide variation albeit by destructive sampling of individual cells (Kalisky *et al*., 2018). Trajectory, RNA-velocity, and optimal-transport methods can order or connect the observed cells when intermediate states, kinetic information, or multiple sampling times are available.(Trapnell *et al*., 2014; Street *et al*., 2018; La Manno *et al*., 2018; Schiebinger *et al*., 2019) However, these popular approaches do not directly solve the more restrictive problem in which two endpoints of a phenomenon are observed but their intermediate transcriptomes are not and still required for a comprehensive investigation of the underlying lineage. For this purpose, Ray *et al*. (2025) proposed the Generative Reconstruction of Artificial Intermediate Lineages (Grail) framework, which formulates intermediate-state reconstruction as a constrained generative problem. Locality-sensitive hashing (LSH) selects diverse endpoint representatives, latent representation learning provides coordinates for pairing and interpolation, and a generative adversarial network (GAN) maps the resulting latent paths to gene-expression space. The ensemble of generated profiles provides explicit, testable hypotheses about intermediate transcriptomic states.

We investigate this framework using scRNA-seq data from Miragaia *et al*. (2019), who profiled Tregs and memory T cells in mouse lymphoid and non-lymphoid tissues and described adaptation trajectories from mesenteric lymph node (mLN) to colon and from skin-draining lymph nodes to skin. The mLN-to-colon system is characterized by a shift from lymphoid-associated markers, such as *Tcf7, Sell*, and *Ccr7*, toward activation and tissue-associated programs involving *Il10, Gzmb, Ccr8, Rora*, and members of the tumor necrosis factor receptor superfamily. In the following sections, we describe Grail and apply it for transcriptomic reconstruction of mLN-to-colon Treg adaptation. Grail is compared with direct expression-space interpolation, the held-out cells are used only for post hoc assessment, and both favorable and unfavorable metrics are reported. Notably, the study provides a use case of Grail while addressing the following questions in the affirmative: (i) whether the generated profiles exhibited endpoint continuity, regular geometry, and biologically coherent marker trends; and (ii) was there a reasonable agreement with the observed cells which were held out.

## 2. Statistical framework of GRAIL

### 2.1. Endpoint reconstruction and latent representation

Let 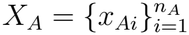 and 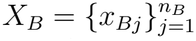 denote two sets of endpoint profiles in ℝ^*p*^. In the present application, each profile is a standardized, log-normalized gene-expression vector. The statistical objective is to construct a family of candidate intermediate distributions *P*_*t*_, 0 *< t <* 1, connecting the two empirical endpoint distributions. Because this family is not identifiable from the endpoints alone, Grail specifies a model-based bridge through three successive operations: selection of diverse endpoint representatives, construction of a lower-dimensional representation for pairing and interpolation, and decoding subject to endpoint reconstruction constraints. The coordinate *t* denotes relative position along the constructed bridge, distinct from measured biological time or independently estimated pseudotime.

Locality-sensitive hashing (LSH) provides a computationally efficient means of sampling representatives from different regions of an endpoint population (Charikar, 2002; Lall *et al*., 2022). In random-hyperplane LSH, the function

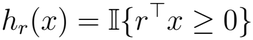

assigns a bit to a profile *x* using a random vector *r*. Profiles with similar directions are more likely to be assigned the same bit, and concatenating multiple bits defines hash buckets. Multiple random hash tables provide complementary partitions of the endpoint profiles. In the present implementation, one candidate is sampled from each occupied bucket, duplicate candidates are removed, and the resulting set is either subsampled or supplemented to obtain the required number of anchors. The hash buckets serve as computational sampling strata for representing local diversity at a reduced computational cost.

The selected anchors provide the training set for an autoencoder, which learns an encoder *E* : ℝ^*p*^ → ℝ^*d*^ and a reconstruction decoder, where *d* ≪ *p* (Hinton and Salakhutdinov, 2006). Each source anchor *a*_*i*_ is paired with its nearest target anchor *b*_*π*(*i*)_ in the encoded space. This many-to-one-capable matching defines a geometric correspondence between endpoint profiles. For each pair, latent interpolation is defined as

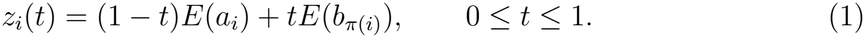

A linear segment in latent space may yield a nonlinear expression profile upon decoding. The learned representation and the pairing scheme thus determine the latent paths, which serve as inputs to the generative model.

### 2.2. Adversarial decoding and endpoint consistency

A generative adversarial network learns a generator through adversarial comparison with real data (Goodfellow *et al*., 2014). In the present implementation, the adversarial term compares generated target-endpoint profiles with their paired real target anchors, whereas a reconstruction term constrains the generator at both endpoints. For a minibatch of *m* pairs and *p* features, the generator objective is given by

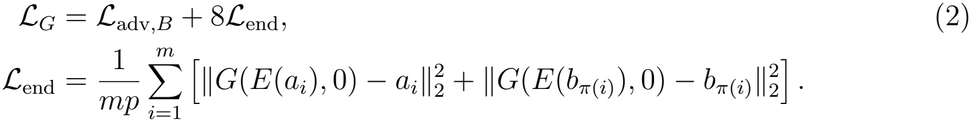

Here, the input to *G* consists of a latent representation concatenated with a noise vector, and ℒ_adv,*B*_ denotes the binary cross-entropy term for the target endpoint. The implementation uses a binary cross-entropy GAN with label smoothing and a discriminator gradient penalty (Gulrajani *et al*., 2017).

After fitting, the intermediate latent states are decoded according to

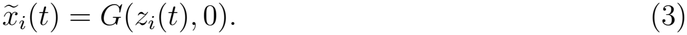

Evaluating the fitted generator at zero noise gives a deterministic decoded path for each anchor pair. Collectively, the paired paths define an ensemble of continuous profiles on the standardized log-expression scale. Figure 2 summarizes the endpoint-to-intermediate reconstruction workflow.

**Figure 2:**
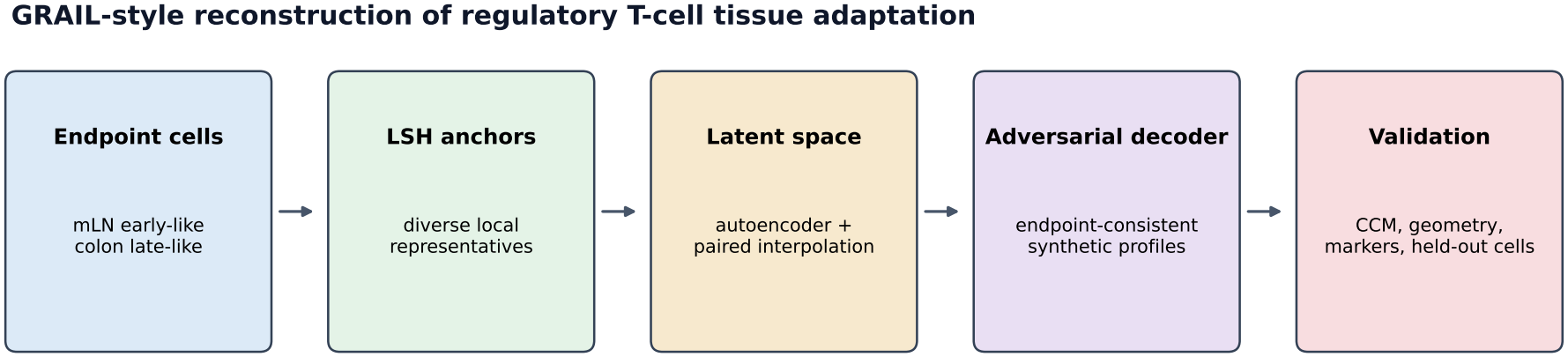
Endpoint-to-intermediate workflow. Early-like mLN and late-like colon Tregs define the endpoint problem. Random-hyperplane LSH selects diverse representatives; an autoencoder supplies latent coordinates; paired latent states are interpolated and decoded by an endpoint-consistent adversarial generator. Post hoc assessment examines endpoint-classifier continuity, trajectory geometry, marker directions, and agreement with held-out cells.

### 2.3. Evaluation of reconstructed profiles

The assessment proceeds through four complementary diagnostics, linking the progression between endpoints to the geometry, gene expression, and distributional properties of the generated profiles. To quantify cell-state continuity, we train a logistic classifier *f* (*x*) = {1 + exp[ − (*w*^⊤^*x* + *b*)] } ^−1^ exclusively on the two real endpoint sets. The classifier-based consistency metric (CCM) at stage *t* is defined as

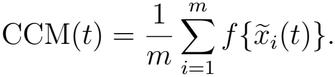

An increasing CCM describes progression toward the target endpoint in the fitted discriminative space. To characterize the geometry of this progression, we project profiles using a fixed principal component analysis (PCA) map Φ and define the stage centroid as 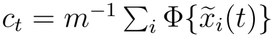 . The trajectory length is ∑_*t*_ ∥*c*_*t*+Δ_ − *c*_*t*_∥ _2_; the mean turning angle quantifies local changes in direction, and straightness is defined as the ratio of endpoint displacement to trajectory length. These quantities summarize the centroid path.

Building on the population-level diagnostics, we examine the expression trends of prespecified genes. For each gene, we compute Spearman’s rank correlation between interpolation stage and mean generated expression and compare its sign with the direction of change supported by the literature. The assessment distinguishes markers used to define the endpoints from additional markers included among the model features. Finally, we examine cross-sectional distributional agreement using held-out cells. We score these cells using the endpoint classifier and select reference cells within a probability window around *t* for each intermediate stage. The generated and reference profiles are projected using the fixed principal-component map, and their discrepancy is summarized by the mean one-dimensional Wasserstein distance across the first ten principal components (PCs). This statistic measures marginal distributional agreement in the selected assessment space.

## 3. Treg tissue-adaptation case study

### 3.1. Data source and endpoint definition

We obtained the processed count matrix and associated metadata for E-MTAB-7311 from the EMBL–EBI Single Cell Expression Atlas (EMBL–EBI Single Cell Expression Atlas, 2019). At the time of access, the resource comprised 35,470 processed cells. After aligning the metadata with the matrix column identifiers, we retained cells from the mLN and colon annotated as CD4-positive, CD25-positive, alpha-beta regulatory T cells. The resulting dataset comprised 4,597 mLN Tregs and 3,527 colon Tregs, yielding a total of 8,124 cells. The original study used samples from pooled mice and characterized tissue adaptation through single-cell analysis across tissues (Miragaia *et al*., 2019).

Counts were normalized to 10^4^ per cell and transformed using log(1 + *x*). Endpoint selection criteria were specified *a priori*. Within the mLN, cells in the bottom 30% of the late-minus-early marker axis were designated as early-like source cells; within the colon, cells in the top 30% were designated as late-like target cells. The early score was based on *Tcf7, Sell, Ccr7*, and *S1pr1*, while the late score was based on *Il10, Gzmb, Ccr8*, and *Rora*. This procedure identified 1,379 source cells and 1,058 target cells. The remaining 5,687 mLN or colon Tregs were excluded from representation learning, feature selection, anchor selection, generator training, and endpoint-classifier fitting, and were retained as a heterogeneous cross-sectional reference for post hoc assessment.

The marker-informed selection accentuates the transcriptomic contrast between the endpoint populations. The eight defining genes consequently serve as calibration markers. To extend the assessment to other components of the tissue-adaptation program, we prespecified eleven additional genes that were not used to define the endpoints: *Bcl2* and *Lef1*, for which expression was expected to decrease, and *Nfil3, Cxcr6, Tnfrsf1b, Tnfrsf4, Tnfrsf18, Batf, Nfkb2, Cd44*, and *Tnfrsf9*, for which expression was expected to increase.

### 3.2. Model implementation and reproducibility

Highly variable genes were selected exclusively from endpoint cells. The 1,000 genes with the highest dispersion ranks were supplemented with marker genes not already included, yielding 1,011 features. The features were standardized using endpoint means and standard deviations and clipped to [ −5, 5]. We selected 500 anchors per endpoint using twenty random-hyperplane hash tables with ten bits per table. An autoencoder with hidden layers of widths 512 and 128 mapped the expression profiles to a 64-dimensional latent space; the decoder mirrored the encoder architecture. The autoencoder was trained for 18 epochs using the Adam optimizer and a mean squared reconstruction loss.

Each source anchor was paired with its nearest target anchor in latent space. The generator consisted of hidden layers of widths 128, 256, and 512, while the corresponding discriminator widths were 512, 256, and 64. Adversarial training employed the Adam optimizer with a learning rate of 2 × 10^−4^, (*β*_1_, *β*_2_) = (0.5, 0.999), label-smoothed real targets of 0.9, a gradient penalty, and the endpoint penalty in Equation (2). The compact implementation used 350 generator updates, a batch size of 96, and a random seed of 7311. Profiles were generated at *t* ∈ {0, 0.25, 0.5, 0.75, 1} with the decoding noise set to zero. Direct interpolation between the paired standardized endpoint anchors,

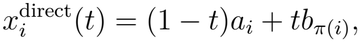

provided a reference for characterizing the effect of latent interpolation and nonlinear decoding on the same anchor pairs. Table 1 summarizes the data partition and computational settings.

**Table 1:** Data partition and computational settings.

| Quantity | Value |
|---|---|
| Processed cells in E-MTAB-7311 matrix | 35,470 |
| mLN Tregs / colon Tregs | 4,597 / 3,527 |
| Early-like source / late-like target | 1,379 / 1,058 |
| Held-out mLN–colon Tregs | 5,687 |
| Features | 1,000 endpoint HVGs + forced markers = 1,011 |
| LSH tables / bits per table | 20 / 10 |
| Anchors per endpoint | 500 |
| Latent dimension / AE epochs | 64 / 18 |
| Adversarial updates / batch size | 350 / 96 |
| Interpolation grid | 0, 0.25, 0.50, 0.75, 1 |
| Random seed | 7311 |

HVG, highly variable gene; AE, autoencoder. The configuration was designed for a CPU-scale demonstration.

The complete analysis script fixes all pseudorandom seeds, records the model configuration and training losses, exports machine-readable tables, and regenerates the computational figures. The accompanying code accesses the publicly available processed E-MTAB-7311 files without redistributing the expression matrix. The reported configuration was retained for the post hoc comparison with held-out cells. Bootstrap intervals for the mean CCM were constructed from 500 cell-level resamples to summarize Monte Carlo uncertainty across generated profiles. The quantitative comparisons are descriptive.

## 4. Results

### 4.1. Endpoint continuity and path geometry

The endpoint autoencoder reconstruction loss decreased from 0.791 to 0.616 over 18 epochs, while the combined endpoint reconstruction term was 0.630 at the final recorded adversarial update. Both losses summarize reconstruction on the standardized feature scale. In principal-component space, the Grail centroids progressed along the principal mLN–colon axis while remaining within the broad support of the observed cell distribution (Figure 3A). Across the five interpolation stages, the centroid path had a length of 8.601, a mean turning angle of 0.216 radians, and a straightness of 0.976. Direct interpolation yielded a straight path, with a length of 8.566, a turning angle of 0, and a straightness of 1.

**Figure 3:**
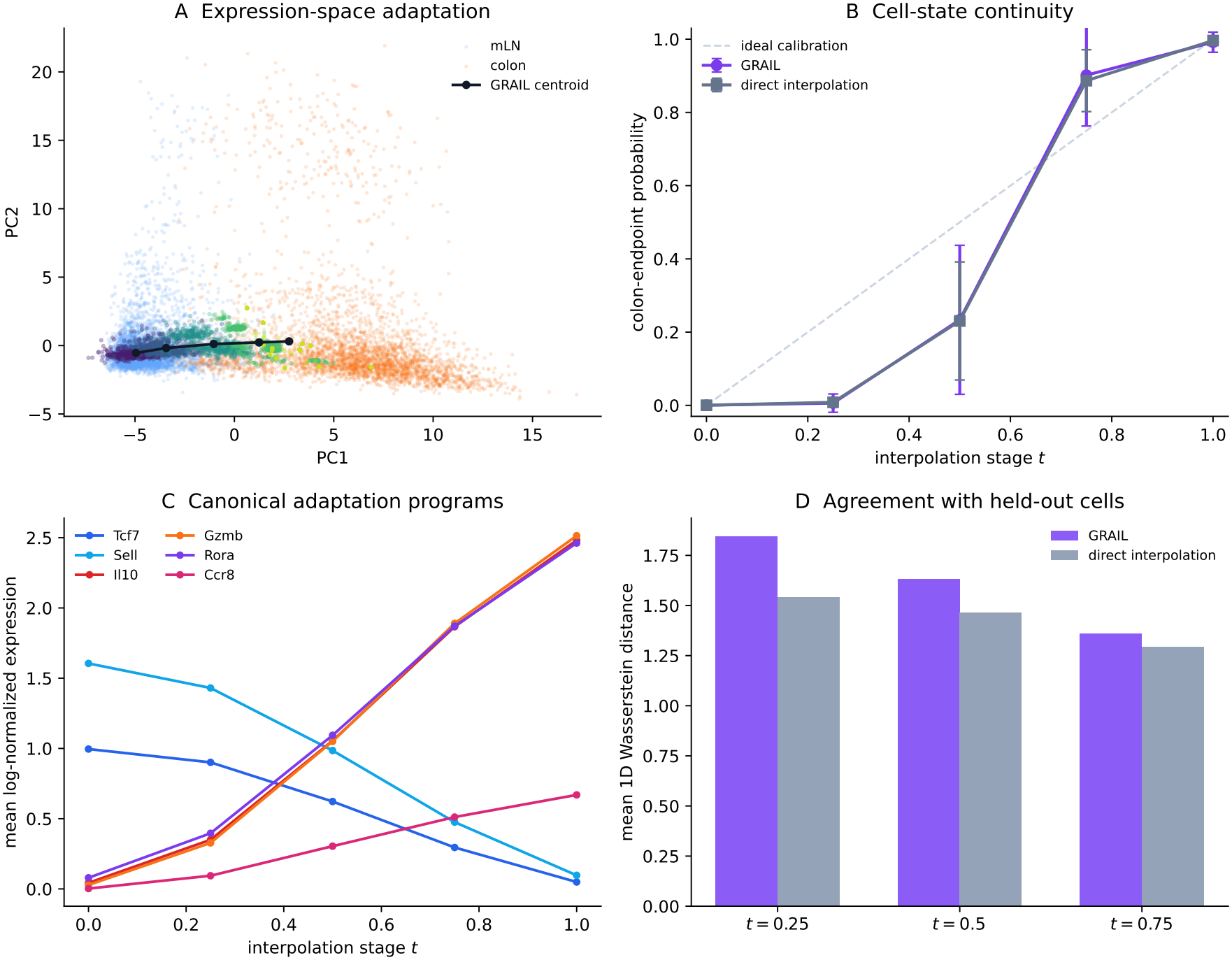
Grail reconstruction of mLN-to-colon Treg adaptation. (A) PCA of all 8,124 Tregs (pale blue, mLN; pale orange, colon) with generated cells colored from early (purple) to late (yellow); black points denote the connected centroids of the generated profiles. (B) mean endpoint-classifier probability with one standard deviation across generated profiles. (C) mean log-normalized expression for selected canonical markers along the Grail path. (D) mean one-dimensional Wasserstein distance across the first ten PCs between each synthetic intermediate and classifier-matched held-out cells; lower values indicate closer marginal agreement. Direct expression-space interpolation is included as a baseline.

The endpoint-classifier probabilities exhibited monotone but nonlinear progression for both reconstruction methods. The mean colon-endpoint probabilities for Grail were 0.001, 0.006, 0.234, 0.902, and 0.992 at *t* = 0, 0.25, 0.5, 0.75, 1, respectively (Figure 3B). The corresponding Spearman rank correlation with interpolation stage was *ρ* = 1.00. Direct interpolation also exhibited strictly monotone progression, with mean probabilities of 0.000, 0.008, 0.230, 0.887, and 0.996. Both curves were sigmoidal rather than linear, a pattern consistent with a relatively narrow transition region in the discriminative expression space.

The 95% cell-bootstrap intervals for the mean Grail classifier probability were 0.216–0.251 at *t* = 0.5 and 0.889–0.914 at *t* = 0.75, summarizing variability in the estimated means across the 500 paired synthetic paths. Having characterized progression in the discriminative and principal-component spaces, we next examine the gene-expression patterns underlying this progression.

### 4.2. Agreement with tissue-adaptation marker directions

The generated marker profiles were broadly consistent with the expected direction of tissue adaptation (Figure 3C). On the log-normalized expression scale, mean expression decreased from approximately 0.996 to 0.049 for *Tcf7* and from 1.605 to 0.097 for *Sell*. Conversely, mean expression increased from 0.043 to 2.482 for *Il10*, from 0.028 to 2.514 for *Gzmb*, from 0.079 to 2.462 for *Rora*, and from 0.003 to 0.669 for *Ccr8*. Of the 19 prespecified markers, 18 exhibited rank correlations with the expected sign (94.7%). Among the 11 genes not used to define the endpoints, 10 exhibited the expected direction of change (90.9%). The sole exception was *Tnfrsf18*, for which mean expression across the five stages exhibited a negative rank correlation despite an expected increase.

Direct interpolation yielded rank correlations with the expected sign for all 19 markers. Its gene-wise means are linear functions of *t*, with their directions determined by the paired endpoint means. The corresponding Grail profiles allow nonlinear expression changes along the latent paths. The next diagnostic examines how the generated profiles compare with observed cells at the distributional level.

### 4.3. Distributional agreement with held-out cells

For the post hoc comparison with held-out cells, the classifier-probability windows contained 158, 190, and 160 observed cells around *t* = 0.25, 0.5, and 0.75, respectively. The mean one-dimensional Wasserstein distances across the first ten PCs were 1.844, 1.631, and 1.357 for Grail, compared with 1.540, 1.463, and 1.292 for direct interpolation. Averaged across the intermediate stages, direct interpolation showed closer agreement with the held-out reference (1.432 versus 1.611). The discrepancy between the two methods was greatest at *t* = 0.25 and diminished toward *t* = 0.75.

The distributional comparison therefore favored direct interpolation at each of the three intermediate stages. Together with the geometry and marker results, it distinguishes the continuity of the nonlinear reconstructed path from its agreement with the observed cross-sectional reference. Table 2 summarizes the four diagnostic categories.

**Table 2:** Comparison of Grail with direct expression-space interpolation.

| Diagnostic | GRAIL | Direct | Preferred direction |
|---|---|---|---|
| CCM stage correlation, Spearman *ρ* | 1.000 | 1.000 | higher |
| Expected marker directions, all | 18/19 | 19/19 | higher |
| Expected directions, non-defining markers | 10/11 | 11/11 | higher |
| Mean PC-wise Wasserstein distance | 1.611 | 1.432 | lower |
| PCA centroid trajectory length | 8.601 | 8.566 | context dependent |
| Mean turning angle, radians | 0.216 | 0.000 | context dependent |
| Centroid straightness | 0.976 | 1.000 | context dependent |

Note: Direct interpolation yields a straight centroid path and monotone gene-wise means by construction. The Wasserstein statistic averages one-dimensional distances across the first ten principal components.

## 5. Discussion

The present study extends statistical modeling of observed cellular populations in high-dimensional representations to generative construction of the unobserved intermediate states therein. Using the observed Treg endpoint transcriptomes of mLN-to-colon adaptation, Grail’s compact implementation generated a smooth endpoint-connected path and recovered the expected direction of change in 18 of the 19 marker programs, including 10 of 11 markers additional to those defining the endpoints. Yet, there are certain limitations of the study: the output layer is unconstrained and standardized continuous predictions are not guaranteed to back-transform to nonnegative log-expression values. While the study reconstructs synthetic continuity, it is not equivalent to recovery of a thus proven biological lineage, which calls for experimental validation.

Tregs are known to control most types of innate and adaptive immune reactions – including autoimmunity, allergy, inflammation, anti-tumor responses and anti-microbe responses, thus, enhancing their potential as immunotherapeutic agents (Ferreira *et al*., 2019; Raffin *et al*., 2020). Over the past decade, a complementary population of Tregs in non-lymphoid tissues was found to facilitate the reduction of inflammation after tissue injury, thus, allowing for repair and regeneration of the tissue.(Wu *et al*., 2022) Generally, the tissue Tregs are composed of a mixture of highly transient tissue-passaging cells, and both their dynamics and heterogeneity must be characterized in finer detail.(Feuerer *et al*., 2026) Recently, deep skew-*t* mixture models were developed (Wu *et al*., 2026) which could be insightful in characterizing such heterogeneous immuno-phenotypes. A review of Gaussian, *t*, skew-*t*, and mixed-response deep mixture models, along with the new MixedDeepMM R interface, showcases various modeling possibilities.(Wu and McLachlan, 2026)

Computational modeling of single-cell dynamics has emerged as an important area of research in the recent years.(Guo *et al*., 2025) Grail can shed light on the unobserved aspects of cell lineages that are complex and dynamic. Usually, such continuously evolving phenomena are unlikely to be captured in their entirety by any pre-fixed set of variables (Ahfock *et al*., 2021) or just at a few discrete time-points (Pyne *et al*., 2026), resembling the proverbial scenario of “the blind men and the elephant”. To design a comprehensive model of the underlying phenomenon, we have, therefore, adopted techniques such as real and synthetic data fusion (Kedem and Pyne, 2021), statistical matching (Ahfock *et al*., 2016, 2022), and generative reconstruction, as demonstrated here.

Over the past two decades, the themes of our research have progressed from the automated identification of cell populations through the characterization and alignment of heterogeneous phenotypes to the generative reconstruction of cellular lineages that provide insights into their dynamic intermediate states. In future work, we will combine the steps of characterization of cellular species and reconstructing their dynamics with an integrated model. Such a model could be particularly useful in monitoring of immune responses, for example, in the course of tissue transplantation.(Mikami and Sakaguchi, 2023) Grail will be extended for extrapolating future outcomes and agentic surveillance of epigenetic modifications during organ-specific aging with implications in autoimmunity and regenerative medicine (Rocamora-Reverte *et al*., 2021). We think such statistically grounded and experimentally testable models of cellular species and their dynamic behavior will serve useful purposes in immunology and associated applications.

## Acknowledgment

The authors declare no conflict of interest.

## References

Aghaeepour, N., Finak, G., The FlowCAP Consortium, The DREAM Consortium, Hoos, H., Mosmann, T. R., Brinkman, R., Gottardo, R., and Scheuermann, R. H. (2013). Critical assessment of automated flow cytometry data analysis techniques. Nature Methods, 10, 228–238.

Ahfock, D., Pyne, S., Lee, S. X., and McLachlan, G. J. (2016). Partial identification in the statistical matching problem. Computational Statistics & Data Analysis, 104, 79–90.

Ahfock, D., Pyne, S., and McLachlan, G. J. (2021). Data fusion using factor analysis and low-rank matrix completion. Statistics and Computing, 31, 58.

Ahfock, D., Pyne, S., and McLachlan, G. J. (2022). Statistical file-matching of non-gaussian data: A game theoretic approach. Computational Statistics & Data Analysis, 168, 107387.

Ali, N., Zirak, B., Rodriguez, R. S., Pauli, M. L., Truong, H. A., Lai, K., Ahn, R., Corbin, K., Lowe, M. M., Scharschmidt, T. C., Taravati, K., Tan, M. R., Ricardo-Gonzalez, R. R., Nosbaum, A., Bertolini, M., Liao, W., Nestle, F. O., Paus, R., Cotsarelis, G., Abbas, A. K., and Rosenblum, M. D. (2017). Regulatory T cells in skin facilitate epithelial stem cell differentiation. Cell, 169, 1119–1129.e11.

Arpaia, N., Green, J. A., Moltedo, B., Arvey, A., Hemmers, S., Yuan, S., Treuting, P. M., and Rudensky, A. Y. (2015). A distinct function of regulatory T cells in tissue protection. Cell, 162, 1078–1089.

Atarashi, K., Tanoue, T., Shima, T., Imaoka, A., Kuwahara, T., Momose, Y., Cheng, G., Yamasaki, S., Saito, T., Ohba, Y., Taniguchi, T., Takeda, K., Hori, S., Ivanov, I. I., Umesaki, Y., Itoh, K., and Honda, K. (2011). Induction of colonic regulatory T cells by indigenous Clostridium species. Science, 331, 337–341.

Benoist, C., Vignali, D. A. A., Flavell, R. A., and Mathis, D. (2025). The history and promise of Treg cells. Immunity, 58, 2934–2939.

Bluestone, J. A., Levings, M. K., Ramsdell, F. J., Rudensky, A. Y., Tang, Q., and Trzonkowski, P. (2026). Regulatory T cells: Master orchestrators of immune tolerance and tissue homeostasis. Frontiers in Science, 4, 1792210.

Burzyn, D., Kuswanto, W., Kolodin, D., Shadrach, J. L., Cerletti, M., Jang, Y., Sefik, E., Tan, T. G., Wagers, A. J., Benoist, C., and Mathis, D. (2013). A special population of regulatory T cells potentiates muscle repair. Cell, 155, 1282–1295.

Charikar, M. S. (2002). Similarity estimation techniques from rounding algorithms. In Proceedings of the 34th Annual ACM Symposium on Theory of Computing, pages 380–388.

EMBL–EBI Single Cell Expression Atlas (2019). E-MTAB-7311: Single-cell RNA sequencing of regulatory T cells and memory T cells in mouse lymphoid and non-lymphoid tissues. https://www.ebi.ac.uk/gxa/sc/experiments/E-MTAB-7311. Accessed 23 July 2026.

Ferreira, L. M. R., Muller, Y. D., Bluestone, J. A., and Tang, Q. (2019). Next-generation regulatory T cell therapy. Nature Reviews Drug Discovery, 18, 749–769.

Feuerer, M., Gray, D. H. D., Rankin, L. C., Schmidleithner, L., and Liston, A. (2026). Tissue regulatory T cells. Annual Review of Immunology, 44, 237–265.

Feuerer, M., Herrero, L., Cipolletta, D., Naaz, A., Wong, J., Nayer, A., Lee, J., Goldfine, A. B., Benoist, C., Shoelson, S., and Mathis, D. (2009). Lean, but not obese, fat is enriched for a unique population of regulatory T cells that affect metabolic parameters. Nature Medicine, 15, 930–939.

Frühwirth-Schnatter, S. and Pyne, S. (2010). Bayesian inference for finite mixtures of univariate and multivariate skew-normal and skew-t distributions. Biostatistics, 11, 317–336.

Goodfellow, I., Pouget-Abadie, J., Mirza, M., Xu, B., Warde-Farley, D., Ozair, S., Courville, A., and Bengio, Y. (2014). Generative adversarial nets. In Advances in Neural Information Processing Systems 27, pages 2672–2680.

Green, D. R., Flood, P. M., and Gershon, R. K. (1983). Immunoregulatory T-cell pathways. Annual Review of Immunology, 1, 439–461.

Gulrajani, I., Ahmed, F., Arjovsky, M., Dumoulin, V., and Courville, A. (2017). Improved training of wasserstein GANs. In Advances in Neural Information Processing Systems 30, pages 5767–5777.

Guo, W., Chen, Z., and Gu, J. (2025). Computational modeling of single-cell dynamics data. Briefings in Bioinformatics, 26, bbaf305.

Hinton, G. E. and Salakhutdinov, R. R. (2006). Reducing the dimensionality of data with neural networks. Science, 313, 504–507.

Ho, H. J., Lin, T.-I., Chang, H.-H., Haase, S. B., Huang, S., and Pyne, S. (2012a). Parametric modeling of cellular state transitions as measured with flow cytometry. BMC Bioinformatics, 13, S5.

Ho, H. J., Pyne, S., and Lin, T.-I. (2012b). Maximum likelihood inference for mixtures of skew student-t-normal distributions through practical EM-type algorithms. Statistics and Computing, 22, 287–299.

Kalisky, T., Oriel, S., Bar-Lev, T. H., Ben-Haim, N., Trink, A., Wineberg, Y., Kanter, I., Gilad, S., and Pyne, S. (2018). A brief review of single-cell transcriptomic technologies. Briefings in Functional Genomics, 17, 64–76.

Kedem, B. and Pyne, S. (2021). Estimation of tail probabilities by repeated augmented reality. Journal of Statistical Theory and Practice, 15, 25.

La Manno, G., Soldatov, R., Zeisel, A., Braun, E., Hochgerner, H., Petukhov, V., Lidschreiber, K., Kastriti, M. E., Lönnerberg, P., Furlan, A., Fan, J., Borm, L. E., Liu, Z., van Bruggen, D., Guo, J., He, X., Barker, R., Sundström, E., CasteloBranco, G., Cramer, P., Adameyko, I., Linnarsson, S., and Kharchenko, P. V. (2018). RNA velocity of single cells. Nature, 560, 494–498.

Lall, S., Ray, S., and Bandyopadhyay, S. (2022). LSH-GAN enables in-silico generation of cells for small sample high-dimensional scrna-seq data. Communications Biology, 5, 577.

Lee, S. X., Leemaqz, K. L., and McLachlan, G. J. (2018). A block EM algorithm for multivariate skew normal and skew t-mixture models. IEEE Transactions on Neural Networks and Learning Systems, 29, 5581–5591.

Lee, S. X., Lin, T.-I., and McLachlan, G. J. (2021a). Mixtures of factor analyzers with scale mixtures of fundamental skew normal distributions. Advances in Data Analysis and Classification, 15, 481–512.

Lee, S. X. and McLachlan, G. J. (2014). Finite mixtures of multivariate skew t-distributions: Some recent and new results. Statistics and Computing, 24, 181–202.

Lee, S. X. and McLachlan, G. J. (2016). Finite mixtures of canonical fundamental skew t-distributions: The unification of the restricted and unrestricted skew t-mixture models. Statistics and Computing, 26, 573–589.

Lee, S. X. and McLachlan, G. J. (2018). EMMIXcskew: An R package for the fitting of a mixture of canonical fundamental skew t-distributions. Journal of Statistical Software, 83, 1–32.

Lee, S. X. and McLachlan, G. J. (2021). On formulations of skew factor models: Skew factors and/or skew errors. Statistics & Probability Letters, 168, 108935.

Lee, S. X. and McLachlan, G. J. (2022). An overview of skew distributions in model-based clustering. Journal of Multivariate Analysis, 188, 104853.

Lee, S. X., McLachlan, G. J., and Pyne, S. (2016a). Application of mixture models to large datasets. In Pyne, S., Prakasa Rao, B. L. S., and Rao, S. B., editors, Big Data Analytics: Methods and Applications, pages 57–74. Springer.

Lee, S. X., McLachlan, G. J., and Pyne, S. (2016b). Modeling of inter-sample variation in flow cytometric data with the joint clustering and matching procedure. Cytometry Part A, 89, 30–43.

Lee, S. X., McLachlan, G. J., and Pyne, S. (2021b). Automated gating and dimension reduction of high-dimensional cytometry data. In Molina-París, C. and Lythe, G., editors, Mathematical, Computational and Experimental T Cell Immunology, pages 281–294. Springer.

Lee, S. X., Ng, S.-K., and McLachlan, G. J. (2017). Finite mixture models in biostatistics. In Rao, A. S. R. S., Pyne, S., and Rao, C. R., editors, Disease Modelling and Public Health, Part A, volume 36 of Handbook of Statistics, pages 75–102. Elsevier.

Mikami, N. and Sakaguchi, S. (2023). Regulatory T cells in autoimmune kidney diseases and transplantation. Nature Reviews Nephrology, 19, 544–557.

Miragaia, R. J., Gomes, T., Chomka, A., Jardine, L., Riedel, A., Hegazy, A. N., Whibley, N., Tucci, A., Chen, X., Lindeman, I., Emerton, G., Krausgruber, T., Shields, J., Haniffa, M., Powrie, F., and Teichmann, S. A. (2019). Single-cell transcriptomics of regulatory T cells reveals trajectories of tissue adaptation. Immunity, 50, 493–504.e7.

Pearson, K. (1894). Contributions to the mathematical theory of evolution. Philosophical Transactions of the Royal Society of London. A, 185, 71–110.

Pyne, S., Hu, X., Wang, K., Rossin, E., Lin, T.-I., Maier, L. M., Baecher-Allan, C., McLachlan, G. J., Tamayo, P., Hafler, D. A., De Jager, P. L., and Mesirov, J. P. (2009). Automated high-dimensional flow cytometric data analysis. Proceedings of the National Academy of Sciences, 106, 8519–8524.

Pyne, S., Hu, X., Wang, K., Rossin, E., Lin, T.-I., Maier, L. M., Baecher-Allan, C., McLachlan, G. J., Tamayo, P., Hafler, D. A., De Jager, P. L., and Mesirov, J. P. (2010). Automated high-dimensional flow cytometric data analysis. In Berger, B., editor, Research in Computational Molecular Biology, volume 6044 of Lecture Notes in Computer Science, pages 577–582, Berlin, Heidelberg. Springer.

Pyne, S., Lee, S. X., and McLachlan, G. J. (2015). Nature and man: The goal of bio-security in the course of rapid and inevitable human development. Journal of the Indian Society of Agricultural Statistics, 69, 117–125.

Pyne, S., Lee, S. X., Wang, K., Irish, J., Tamayo, P., Nazaire, M.-D., Duong, T., Ng, S.-K., Hafler, D. A., Levy, R., Nolan, G. P., Mesirov, J. P., and McLachlan, G. J. (2014). Joint modeling and registration of cell populations in cohorts of high-dimensional flow cytometric data. PLoS ONE, 9, e100334.

Pyne, S., Ray, D., and Ray, M. (2026). Automated generation of personalized trajectories of aging phenotypes with DyViA-GAN. Frontiers in Aging, 7, 1724246.

Qi, Y., Fang, Y., Sinclair, D. R., Guo, S., Alberich-Jorda, M., Lu, J., Tenen, D. G., Kharas, M. G., and Pyne, S. (2020). High-speed automatic characterization of rare events in flow cytometric data. PLoS ONE, 15, e0228651.

Raffin, C., Vo, L. T., and Bluestone, J. A. (2020). Treg cell-based therapies: Challenges and perspectives. Nature Reviews Immunology, 20, 158–172.

Ray, S., Das Mandal, S., Lall, S., and Pyne, S. (2025). Generative reconstruction of unobserved cellular dynamics using single-cell transcriptomic trajectories. bioRxiv,. Preprint.

Ray, S. and Pyne, S. (2012). A computational framework to emulate the human perspective in flow cytometric data analysis. PLoS ONE, 7, e35693.

Rocamora-Reverte, L., Melzer, F. L., Würzner, R., and Weinberger, B. (2021). The complex role of regulatory T cells in immunity and aging. Frontiers in Immunology, 11, 616949.

Rossin, E., Lin, T.-I., Ho, H. J., Mentzer, S. J., and Pyne, S. (2011). A framework for analytical characterization of monoclonal antibodies based on reactivity profiles in different tissues. Bioinformatics, 27, 2746–2753.

Sakaguchi, S., Sakaguchi, N., Asano, M., Itoh, M., and Toda, M. (1995). Immunologic self-tolerance maintained by activated T cells expressing IL-2 receptor alpha-chains (CD25). breakdown of a single mechanism of self-tolerance causes various autoimmune diseases. Journal of Immunology, 155, 1151–1164.

Schiebinger, G., Shu, J., Tabaka, M., Cleary, B., Subramanian, V., Solomon, A., Gould, J., Liu, S., Lin, S., Berube, P., Lee, L., Chen, J., Brumbaugh, J., Rigollet, P., Hochedlinger, K., Jaenisch, R., Regev, A., and Lander, E. S. (2019). Optimal-transport analysis of single-cell gene expression identifies developmental trajectories in reprogramming. Cell, 176, 928–943.e22.

Street, K., Risso, D., Fletcher, R. B., Das, D., Ngai, J., Yosef, N., Purdom, E., and Dudoit, S. (2018). Slingshot: Cell lineage and pseudotime inference for single-cell transcriptomics. BMC Genomics, 19, 477.

Trapnell, C., Cacchiarelli, D., Grimsby, J., Pokharel, P., Li, S., Morse, M., Lennon, N. J., Livak, K. J., Mikkelsen, T. S., and Rinn, J. L. (2014). The dynamics and regulators of cell fate decisions are revealed by pseudotemporal ordering of single cells. Nature Biotechnology, 32, 381–386.

Wu, J. and McLachlan, G. J. (2026). Deep mixture models: A statistical review with R. arXiv preprint 2611.22149.

Wu, J., Ren, B., Wang, D., and Lin, H. (2022). Regulatory T cells in skeletal muscle repair and regeneration: Recent insights. Cell Death & Disease, 13, 680.

Wu, J., Wang, Y.-G., and McLachlan, G. J. (2026). Deep skew-t mixture models. arXiv preprint 2609.00773.

